# AcrHolo: Homolog-conditioned Protein Representations for Anti-CRISPR Classification

**DOI:** 10.64898/2026.11.30.770110

**Authors:** Turgay Bulut, Emre Sefer

## Abstract

**Motivation:** Anti-CRISPR sequence diversity complicates identification. We test whether homolog conditioning improves classification beyond sequence embeddings and aligned evolutionary features.

**Methods:** To detect Anti-CRISPR sequences, we propose AcrHolo, which encodes each query with retrieved, complete, unaligned homologs using E1 and summarizes query states by their mean and standard deviation. We combine these features with ESM-2 embeddings, MSA Transformer alignment embeddings, and homolog-frequency profiles in a class-balanced, L2-regularized logistic classifier with separate Platt calibration. All encoders remain frozen.

**Results:** Across five matched family-held-out development folds, balanced accuracy reached 81.9%, exceeding the three-branch baseline by 1.6 percentage points and exceeding query-only E1 by 2.4 points. Removing any branch reduced balanced accuracy. On exploratory benchmarks, AcrHolo led internal ranking point estimates against AcrPLMEvo and five predictors and correctly classified 42 of 44 external proteins. Balanced accuracy was 96.2% on 200 additional source-labeled proteins.

**Availability and Implementation:** Code at https://github.com/turgaybulut/AcrHolo.

**Supplementary Information:** Supplementary data are available at *Bioinformatics* online.

## 1. Introduction

Anti-CRISPR (Acr) proteins counter bacterial CRISPR-Cas immunity (Barrangou et al., 2007; Bondy-Denomy et al., 2012) by inhibiting processes such as DNA binding and Cas3 recruitment (Bondy-Denomy et al., 2015; Rauch et al., 2017). Timed AcrIIA4 delivery reduced off-target Cas9 editing in tested human cells (Shin et al., 2017). Their functional diversity supports CRISPR control but complicates sequence-based identification. Candidate prioritization, therefore, requires sensitivity to diverse Acrs and discrimination from background proteins, supporting subsequent experimental validation.

Discovery combines genomic clues, including self-targeting spacers and nearby helix-turn-helix genes (Watters et al., 2018; Gussow et al., 2020), with sequence-based prediction. AcRanker prioritizes candidates (Eitzinger et al., 2020); PreAcrs, AcrPred, and EnAcrPred learn from protein descriptors (Zhu et al., 2022; Dao et al., 2023; Liu et al., 2026). DeepAcr was applied to Cas13b inhibitor screening (Wandera et al., 2022), while AcrNET integrates language-model, evolutionary, and structural features (Li et al., 2023). AcrPLMEvo combines ESM-2 adaptation informed by position-specific scoring matrices (PSSMs) with profile features (Tan et al., 2026), using weight-decomposed low-rank adaptation (DoRA) (Liu et al., 2024).

Protein language models learn transferable sequence representations (Rives et al., 2021; Lin et al., 2023). A homolog-aware encoder can supplement pretrained knowledge with retrieved family context during prediction. Homolog information enters through PSSMs (Altschul et al., 1997), multiple sequence alignment (MSA) representations (Rao et al., 2021), aligned retrieval in Tranception (Notin et al., 2022), or unaligned families in PoET (Truong and Bepler, 2023). Tranception and PoET provide variant-scoring readouts, whereas E1 supplies query representations conditioned on complete, unaligned homologs for a separate classifier (Jain et al., 2025).

Alignment-based features summarize variation at corresponding positions. Complete homolog chains also retain sequence regions outside the query-aligned spans, motivating a complementary representation that does not require residue correspondence. We investigate whether complete-homolog conditioning improves classification beyond sequence embeddings and aligned evolutionary features. To this end, we introduce AcrHolo, combining four branches (Fig. 1): ESM-2 query embeddings, MSA Transformer alignment embeddings, explicit residue-frequency descriptors, and E1 query states conditioned on complete homolog chains. All encoders remain frozen, with only the classifier and calibrator learning from Acr labels. Matched family-held-out comparisons with query-only E1 test conditioning using the same encoder and feature dimension, while branch refits assess complementarity. We assess classification beyond development on additional natural proteins, while inhibition and mutant-function panels examine whether classification scores also reflect system-specific inhibition or quantitative activity.

**Figure 1.**
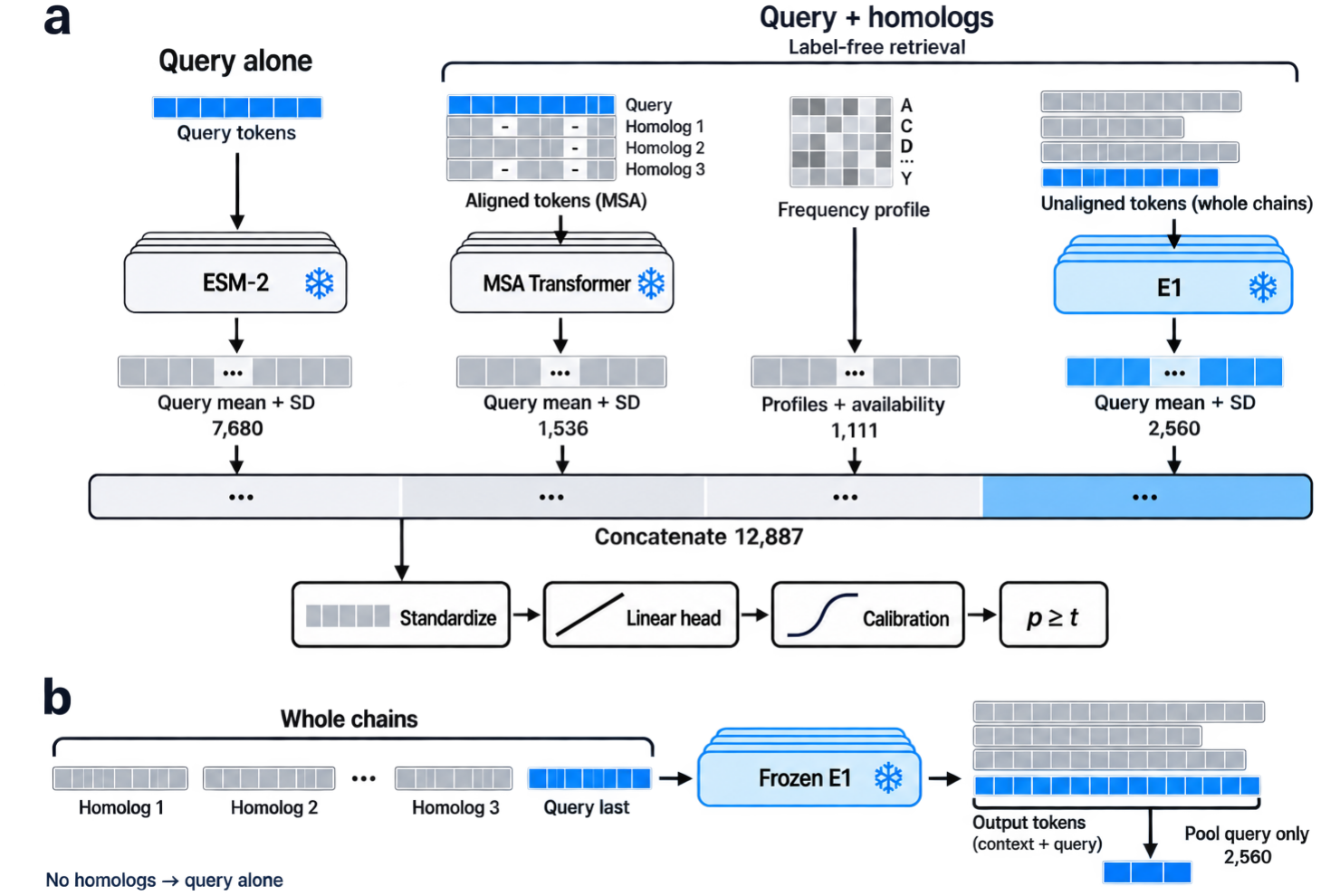
AcrHolo adds whole-chain homolog context to frozen query representations. (a) Four branches feed a calibrated linear classifier. (b) E1 conditions query states on preceding complete, unaligned homologs, then pools query residues only. Without homologs, it encodes only the query. Drawings are schematic. **Alt text:** Frozen encoders and frequency profiles supply four feature blocks to a calibrated classifier. E1 processes homolog chains before the query and pools only query states.

## 2. Methods

### 2.1. Study design and populations

We preserved AcrPLMEvo’s training (1,107 proteins, including 205 positives), internal (286), and external (44) populations and labels (Tan et al., 2026). Training-only MMseqs2 connected components at 30% identity and 80% reciprocal coverage defined operational families (Steinegger and Söding, 2017). Five-fold stratified group partitioning (shuffle seed 42) reserved one fold for calibration (221 proteins) and four for development (886). Families remained intact, reducing sequence-similarity overlap (Teufel et al., 2023). Evaluation labels entered only the metric calculation during fixed-model scoring.

We inspected the original internal, external, and Katz outcomes prior to the E1 study; they remain exploratory. Additional-source eligibility, endpoints, and the predictor were fixed before scoring. We excluded exact matches to previously used sequences and to families linked to the 74-protein Merchant design panel, which was used only as an exclusion reference (Merchant et al., 2025). We recorded other training, earlier evaluation, and augmentation family links. The PreAcrs family-new subset comprised 97 proteins with no family links to the training, earlier evaluation, or augmentation datasets. Supplementary Table S2 and Methods S2 define these populations, all of which are reanalyzed from published data.

### 2.2. Homolog retrieval and query-coordinate alignments

GPU MMseqs2 searched UniRef50 release 2026_03, excluding reference sequences exactly matching the original training, internal, or external benchmarks (Kallenborn et al., 2025; Suzek et al., 2014). Searches require E-value ≤ 10^−3^, query coverage *≥* 0.5 and at most 1,000 candidates. We ranked hits by E-value and target identifier, then removed exact query matches and duplicate complete targets. Both aligned and whole-chain branches used these retrievals.

We projected pairwise hits onto query coordinates by discarding query-relative insertions and replacing deletions and uncovered positions with gaps. The query occupied the first row. This provides one column per query residue for MSA Transformer and frequency descriptors. E1 receives complete target sequences, retaining residues outside query-aligned spans.

### 2.3. Four-branch architecture

For a query *x* = (*x*_1_, …, *x*_*L*_), each embedding branch produces query-residue states *H* = (*h*_1_, …, *h*_*L*_). We summarize their average and variation along the sequence using:

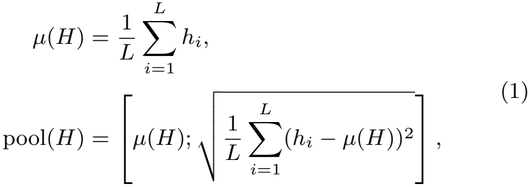

where the square and square root both act elementwise. Pooling includes only query residues, excluding padding and boundary tokens. The resulting vectors are not L2-normalized. All three protein encoders remain frozen throughout development and final fitting.

#### 2.3.1. ESM-2 sequence representation

The ESM-2 650M model (`esm2_t33_650M_UR50D`) represents the query without retrieved homolog context (Lin et al., 2023). This branch supplies pretrained sequence features even when retrieval returns no homologs. We concatenate the 1,280-dimensional residue states from layers 16, 24, and 33 before pooling, giving 3 ×1, 280 ×2 = 7, 680 features. Intermediate and final layers provide features from several encoder depths. Mean and standard-deviation pooling retain both average activation and variation along the query. Queries longer than 1,022 residues use overlapping windows with a stride of 511 and a final window ending at the last residue. Overlapping states are averaged before pooling the complete query.

#### 2.3.2. MSA Transformer alignment representation

MSA Transformer is pretrained to reconstruct masked residues in alignments from many protein families (Rao et al., 2021). It interleaves row attention along sequence positions with column attention across homologs at the same aligned position. Row-attention maps are shared across alignment rows, allowing relationships between positions to be modeled jointly while accounting for variation across homologs. In AcrHolo, this provides a learned representation of the query within its retrieved family context, complementing the explicit counts from the frequency branch.

We use MSA-1b 100M (esm_msa1b_t12_100M_UR50S) with at most 64 rows, including the query. When more rows are available, we select a diverse subset by starting with the query and repeatedly adding the row that maximizes the sum of Hamming distances to the selected rows. Ties follow retrieval order, which is restored among selected rows before encoding. We pool only layer-12 query-row states, yielding 768 × 2 = 1, 536 features. Thus, homologs alter the query representation through attention rather than contributing pooled vectors separately. Windows contain at most 1,023 query positions, with the same stride and overlap averaging as ESM-2. Without any eligible homologs, the input contains only the query.

#### 2.3.3. Homolog-frequency descriptors

Explicit frequency descriptors complement the learned alignment representation. We use the query and up to 16 distinct homologs in retrieval order. Let *n*_*ia*_ count canonical amino acid *a* at query position *i* across these rows. Gaps and noncanonical residues contribute no count. A uniform pseudocount with total mass one gives:

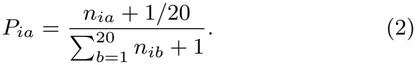

We adapt AcrPLMEvo’s profile reductions to these frequencies rather than PSI-BLAST log-odds scores (Tan et al., 2026; Altschul et al., 1997). The block contains 310 lag-covariance values (lags 1-10 over 20 amino acids and 11 reduced columns), 400 mean-frequency values conditioned on query-residue identity, and 400 adjacent-position frequency products. These summarize how frequencies vary along the sequence, which residues are frequent at positions bearing each query amino acid, and neighboring frequency patterns, respectively. These explicit profile summaries complement learned attention features. Adjacent products do not estimate evolutionary couplings. A binary homolog-availability indicator brings the dimension to 1,111. Without homologs, the entire block is zero before standardization. Supplementary Methods S1 defines the reductions and short-sequence cases.

#### 2.3.4. Homolog-conditioned E1 representation

E1 is a retrieval-augmented protein encoder pretrained by masked-residue reconstruction on sets of homologous sequences (Jain et al., 2025). It accepts complete, unaligned chains, with boundary tokens and sequence identifiers distinguishing proteins. Its layers combine bidirectional attention within each chain with global block-causal attention every third layer. In a global layer, each residue can attend to its own chain and preceding chains, so chain order controls access to homolog context.

We use E1-600m and order accepted homologs *c*_1_, …, *c*_*K*_ as (*c*_1_, …, *c*_*K*_, *x*), with the query last. All query positions can attend to all accepted chains without aligned columns. This complements MSA Transformer’s query-coordinate context with complete homolog sequences. We encode the unmasked input and retain the 1,280-dimensional query states after final RMS normalization. Equation 1 produces 2,560 features by pooling only query states. Our readout uses these contextual embeddings as inputs to the classifier, rather than E1’s amino acid prediction probabilities.

The 4,096-token budget reserves the complete query and four boundary tokens. In retrieval order, each homolog is included if its complete sequence and four boundary tokens fit. Oversized chains are skipped without cropping. Normalization precedes self-match removal and deduplication. Queries longer than 4,092 residues are rejected. Without accepted chains, E1 encodes the query alone (78 of 1,107 training proteins). The matched query-only control omits all homolog chains while retaining the encoder, state extraction, and pooling. This isolates the change in context while holding model size and feature dimension fixed. Supplementary Methods S1 gives normalization and numerical settings.

### 2.4. Feature integration and calibrated classification

We concatenate the four blocks into a 12,887-dimensional vector:

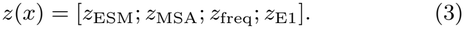

Each feature is centered and scaled using fitting-set means and population standard deviations, with unit scale for constant columns. A class-balanced, L2-regularized logistic classifier (*C* = 1) learns a margin 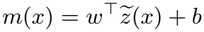 from the standardized vector 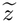 (Pedregosa et al., 2011). The head combines sequence-only, learned alignment, explicit frequency, and whole-chain contextual features while keeping their extractors fixed.

Separate calibration proteins supply an unweighted Platt-style logistic mapping (*C* = 1) (Platt, 2000):

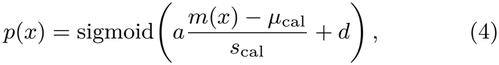

where *µ*_cal_ and *s*_cal_ are the calibration-margin mean and population standard deviation (unit scale if constant), and *a, d* are fitted on calibration labels. We select the highest threshold *t ∈* [0.05, 0.95] for which *p ≥ t* retains at least *⌈*0.95*n*_+_*⌉* of the *n*_+_ calibration positives. A configuration is invalid if none qualify. This prioritizes candidate retention through empirical calibration recall, without guaranteeing recall or probability calibration in new populations.

### 2.5. Matched development comparisons and final fitting

Five outer family-held-out folds compared three-branch (all but E1) with query-only and homolog-conditioned E1 extensions (Fig. 2). Inner family splits assigned one of five folds to calibration and four to fitting, using seed 42 for all splits. Candidates shared partitions and fitting/calibration settings, with separately fitted scalers, heads, and calibrators. Candidates with feasible recall-constrained cutoffs in every fold were ranked by mean balanced accuracy, specificity, and then average precision (AP). Homolog-conditioned E1 had to exceed three-branch balanced accuracy by at least 0.01 and outperform query-only E1 on that metric.

**Figure 2.**
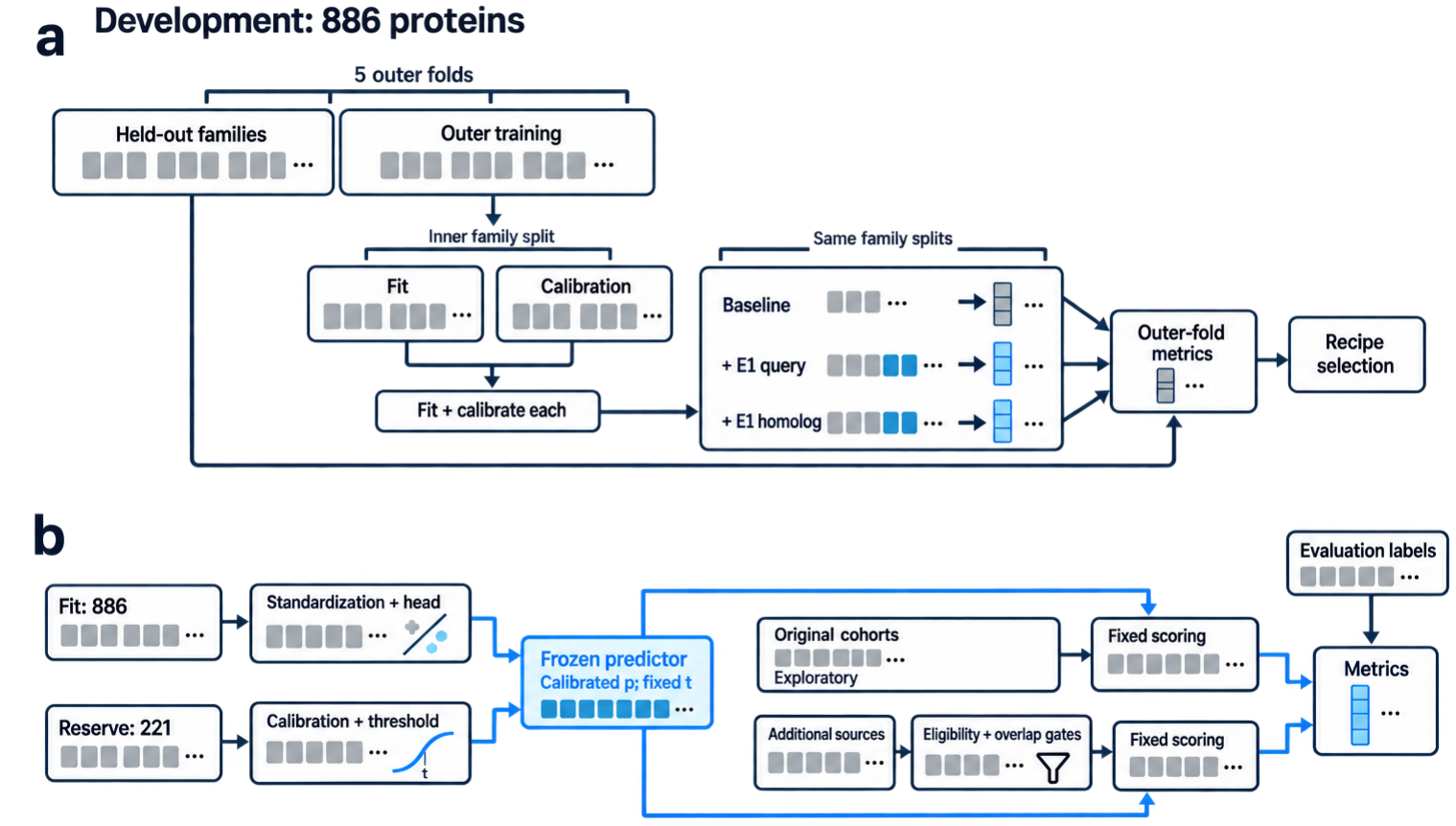
Selection, calibration, and evaluation have separate data roles. (a) Family-held-out comparisons use calibration splits within outer training partitions. (b) Final fitting uses development proteins and a separate calibration reserve. The frozen predictor scores exploratory original cohorts and additional populations with eligibility fixed beforehand. Evaluation labels enter only metrics. Drawings are schematic. **Alt text:** Family-separated folds compare representations. A classifier fitted on development proteins and calibrated on reserved proteins is frozen before evaluation.

Branch removal and standalone refits re-estimated all fitted components on these partitions. Standalone E1 retained conditioning. Including both full and query-only E1 gave 10 configurations without selecting a replacement model.

Final fitting used 886 development proteins without augmentation. Calibration on the 221-protein reserve retained 39 of 41 positives (cutoff, approximately 0.1178). Fitted components and cutoff were frozen for evaluation (Supplementary Methods S1). Because E1 followed earlier selection of the three-branch baseline and recall policy, matched estimates remain conditional on accumulated model selection (Varma and Simon, 2006).

### 2.6. Evaluation endpoints and comparators

PreAcrs supplied 200 source-annotated proteins with annotation-derived backgrounds (Zhu et al., 2022). Its nested 97-protein family-new subset had no training, earlier evaluation, or augmentation family links. Katz (12 inhibitors, 19 nonhits) and Census (11 type I-E nonhits) assessed inhibition (Katz et al., 2024; Taranenko et al., 2025). Nonhits indicate no detected inhibition under the tested conditions. Variant endpoints were mean plating efficiency (17 AcrIF7) and mean ordinal fluorescence-sort bin (2,646 AcrIIA5) (Figueroa et al., 2023; Stadelmann et al., 2024a), each from one training-related parent. AcrIIA5 measures CRISPRi relief, not nuclease-cleavage potency. Merchant-linked AcrIIA4 variants were excluded (Supplementary Methods S2; Fig. S1).

Published-method benchmark entries were taken from reports or author-released outputs, not generated by locally retraining or rerunning those methods (Tan et al., 2026, n.d.b). External AcrPLMEvo metrics were recalculated from released predictions at the authors’ cutoff of 0.15 (Tan et al., n.d.a). Sources and selection procedures are detailed in Supplementary Methods S1. Additional panels compared the frozen three-branch predictor (cutoff, approximately 0.1119) because callable AcrPLMEvo was unavailable. These deployed contrasts include separate heads and calibrators. Development controls the homolog-context comparison.

### 2.7. Performance and uncertainty

We report AP, ROC AUC, accuracy, F1, and Matthews correlation coefficient (MCC) (Saito and Rehmsmeier, 2015). Balanced accuracy averages recall and specificity. Development metrics are equal-weight fold means. Conditional 95% intervals use 10,000 shared paired bootstrap draws, resampling intact families for development and additional natural panels, and cases within class for the original benchmarks. Exact McNemar tests compare decisions. Intervals exclude search, refitting, and calibration uncertainty. No multiplicity adjustment was applied. With no positive misses, empirical intervals cannot quantify false-negative risk in unobserved families. Within-parent Spearman correlations are descriptive (Supplementary Methods S3).

## 3. Results

### 3.1. Homolog conditioning improves family-held-out classification

AcrHolo achieved a mean balanced accuracy of 0.8189 and AP of 0.8619 across five family-held-out folds (Fig. 3b,c). Balanced accuracy exceeded the three-branch baseline (0.8025) in four folds and query-only E1 (0.7949) in all five, satisfying the selection criterion. Paired gains were 1.64 percentage points over three-branch (conditional 95% interval, 0.49-2.94) and 2.41 over query-only E1 (0.53-4.29; Fig. 3f).

**Figure 3.**
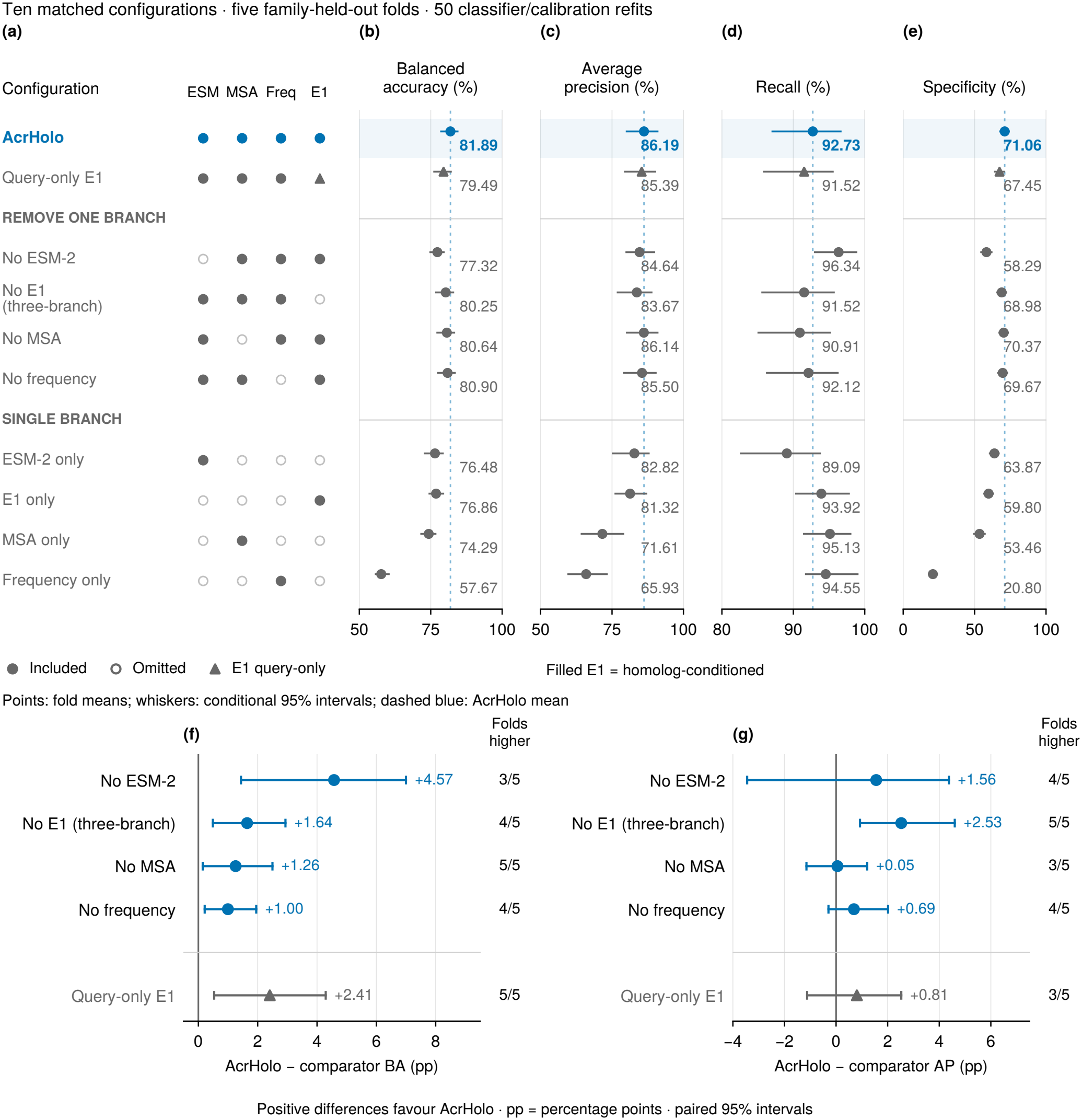
Four representations contribute complementary classification information. (a) Filled E1 indicates homolog conditioning, triangles query-only E1, and open circles omitted branches. No E1 denotes the three-branch baseline. (b-e) Metrics are equal-weight five-fold means (%), with dashed lines marking AcrHolo. Axis ranges differ. (f,g) Paired gains are AcrHolo minus the comparator (percentage points). Counts give folds favoring AcrHolo. Conditional 95% intervals use 10,000 shared family-bootstrap draws, holding fits/calibration fixed and excluding model-search uncertainty. Blue bold identifies AcrHolo, not significance. **Alt text:** Ten configurations compare branch composition and classification metrics. AcrHolo leads in mean balanced accuracy and average precision. Removing ESM-2 raises recall but lowers specificity. Paired branch-removal balanced-accuracy intervals exclude zero, while several average-precision intervals cross zero.

Relative to three-branch, AP increased by 0.0253 and ROC AUC by 0.0090, with paired intervals excluding zero. Ranking intervals against query-only E1 included zero.

### 3.2. All four branches contribute to classification

Across ten configurations and 50 classifier/calibration refits, AcrHolo led in mean balanced accuracy and AP (Fig. 3a-c; Supplementary Table S3). Removing ESM-2 reduced balanced accuracy the most, by 4.57 points (1.44-7.00), with lower specificity (0.5829 versus 0.7106) despite higher recall (0.9634 versus 0.9273; Fig. 3d,e). Removing MSA, frequency profiles, or E1 reduced balanced accuracy by 1.26, 1.00, and 1.64 points, with all paired intervals excluding zero (Fig. 3f). AP intervals for ESM-2, MSA, and frequency removal included zero (Fig. 3g).

The full AcrHolo classifier exceeded every standalone branch in balanced accuracy, with standalone values ranging from 0.5767 to 0.7686 (Fig. 3b). Its gain over conditioned E1 was 5.03 percentage points (paired interval, 1.46-7.55), supporting the combined representation.

### 3.3. Ranking and operating-point performance

AcrHolo achieved internal AP of 0.7846 and ROC AUC of 0.9664, the highest point estimates among the eight displayed predictors (Fig. 4a,b; Supplementary Table S4). Internal F1/MCC were 0.5581/0.5540, versus 0.6774/0.6500 for the AcrPLMEvo reference under different operating policies. Against three-branch, 11 fewer false positives and one fewer true positive yielded 13 paired gains versus three losses (nominal exact *p* = 0.0213). AP and balanced-accuracy difference intervals included zero.

**Figure 4.**
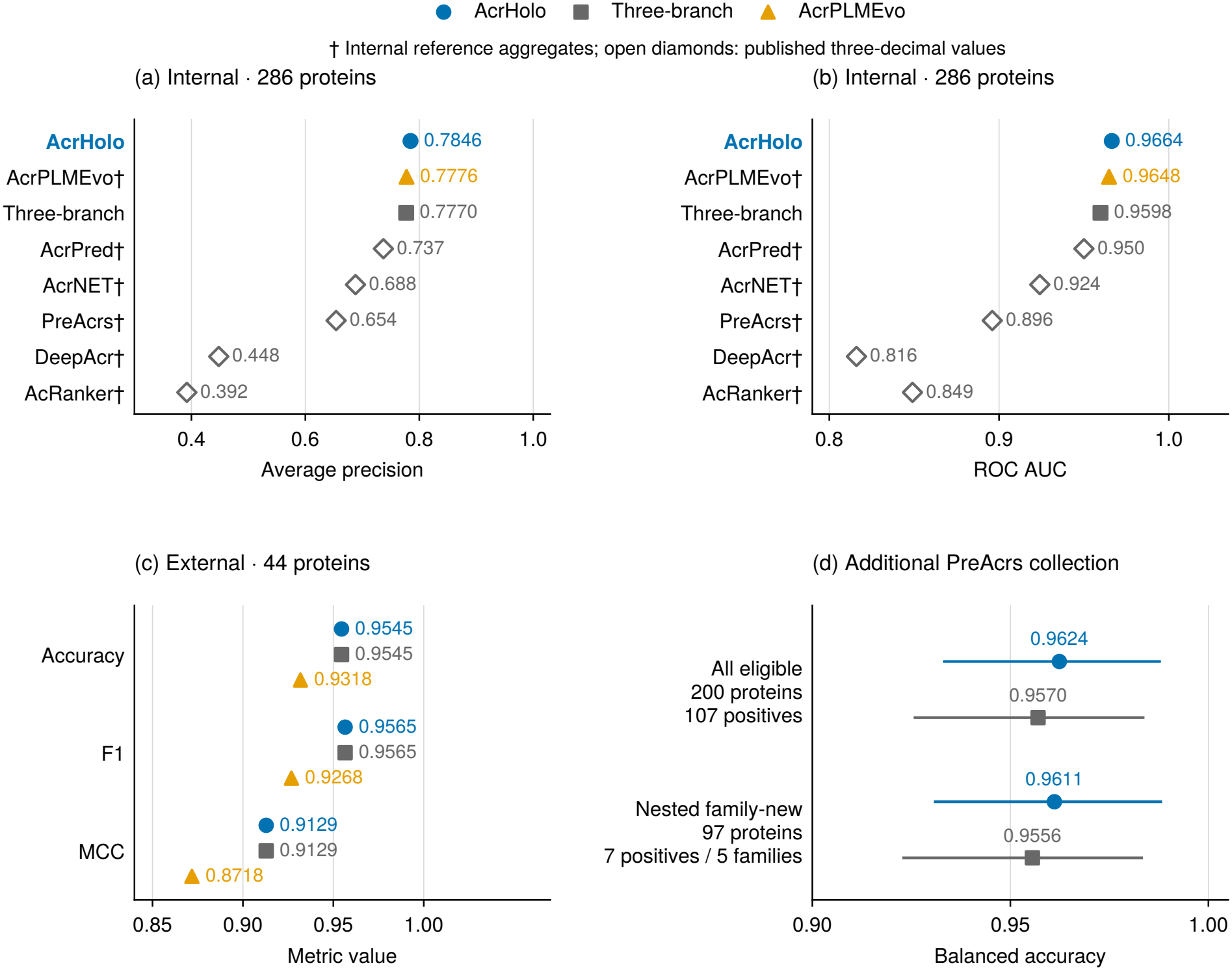
Classification across original and additional cohorts. (a,b) Internal AP/ROC AUC covers 26 positives among 286 proteins. Daggers mark author-reported internal aggregates (Tan et al., 2026, n.d.b). (c) External accuracy, F1, and MCC at frozen cutoffs are descriptive point estimates without uncertainty bars. AcrPLMEvo metrics use author-released predictions. Cutoffs differ (paired accuracy versus AcrPLMEvo, *p* = 1.0). Original cohorts are exploratory. (d) PreAcrs balanced accuracy is shown with conditional 95% family-bootstrap intervals. Both gain intervals include zero. The nested family-new subset has seven positives in five families. Backgrounds are annotation-derived. Supplementary Tables S4 and S5 provide all metrics. **Alt text:** AcrHolo leads internal average precision and ROC AUC among eight predictors. AcrHolo correctly classifies 42 of 44 external proteins, with decisions matching three-branch. PreAcrs balanced accuracies are similar for both frozen predictors, and paired gain intervals include zero.

Externally, AcrHolo correctly classified 42 of 44 proteins (95.45% accuracy), including all 22 positives, versus 41 (93.18%) for AcrPLMEvo (Fig. 4c). It recovered three author false negatives but introduced two false positives (exact McNemar *p* = 1.0). AcrHolo had higher F1/MCC point estimates at the respective cutoffs, with slightly lower AP/ROC AUC (Supplementary Fig. S4). Calls matched three-branch. Supplementary Fig. S3 shows precision-recall curves and operating points.

### 3.4. Additional natural proteins

On 200 previously unscored PreAcrs proteins, AcrHolo detected all 107 source positives and rejected 86 of 93 annotation-derived backgrounds (balanced accuracy, 0.9624; Fig. 4d; Supplementary Table S5). Three-branch detected the same positives with one extra background call. The 0.54-point paired gain interval included zero.

In the nested 97-protein family-new subset, AcrHolo detected all seven positives across five families and rejected 83 of 90 backgrounds (balanced accuracy: 0.9611, and precision: 0.50). The paired gain interval included zero. This nested evaluation has limited positive-family coverage and is not an independent replication.

### 3.5. Scope in functional assays

Katz inhibition ranking was near chance (ROC AUC, 0.5175), with calls matching the three-branch. Among 11 Census nonhits, AcrHolo made four positive calls versus five for three-branch. The paired interval included zero (Supplementary Table S6).

Within-parent correlations were −0.0135 for AcrIF7 plating efficiency and 0.0333 for AcrIIA5 mean sort bin in the two training-related parents (Supplementary Table S7; Fig. S2). Both predictors scored all 2,874 eligible additional classification, census, and mutant sequences without extraction failures.

## 4. Discussion

The matched E1 comparison supports homolog context as additional classification information. Query-only E1 did not improve mean balanced accuracy over three-branch, whereas homolog-conditioned E1 outperformed the query-only control in every fold. Holding the encoder and feature dimension fixed distinguishes this gain from simply adding another embedding block. The strongest evidence concerns balanced accuracy, whereas ranking intervals against query-only E1 included zero.

MSA states and frequency summaries remain useful alongside complete-chain E1 context, as removing either reduced balanced accuracy, and the full classifier exceeded standalone conditioned E1 by 5.03 points (Fig. 3). ESM-2’s contribution through specificity further supports the combination of query and homolog information. These effects depend on correlated features, dimensions, and regularization. They support complementarity under the fitted model, without identifying residues outside aligned spans as the source of improvement.

Frozen encoders concentrate supervised learning in the classifier and calibrator, offering an alternative to AcrPLMEvo’s PSSM-aware DoRA adaptation (Tan et al., 2026). Extracted representations can be reused across these refits. Incomplete comparator provenance, varying thresholds, and uncertain gains in paired external accuracy preclude general superiority claims.

The PreAcrs collection extends the evaluation of AcrHolo to additional natural proteins (Zhu et al., 2022), but its family-new subset covers only five positive families, with a precision of 0.50. Precision depends on prevalence (Saito and Rehmsmeier, 2015). More unseen positive families and matched query-only controls are needed to test whether the conditioning gain persists beyond development.

Classification scores did not establish system-specific inhibition prediction (Katz et al., 2024; Taranenko et al., 2025) or track within-parent plating or CRISPRi measurements (Figueroa et al., 2023; Stadelmann et al., 2024a). Assay-specific supervision or likelihood-based mutation scores merit evaluation (Meier et al., 2021).

Remaining uncertainty reflects accumulated selection (Varma and Simon, 2006), omitted search/refitting variability, remote homology, and unverified retrieval/pretraining overlap. Context-matched controls and analyses stratified by homolog depth and training similarity would clarify where conditioning is most useful.

## 5. Conclusion

AcrHolo combines ESM-2 query embeddings, MSA Transformer alignment representations, explicit frequency descriptors, and E1 states conditioned on complete homolog chains. Matched family-held-out comparisons showed mean balanced-accuracy gains of 2.41 percentage points over query-only E1 and 1.64 points over three-branch. Gains over query-only E1 occurred in all five folds, and branch refits supported the four representations’ complementarity under the selected procedure.

The frozen-encoder design brings sequence, aligned-family, and whole-chain information into a shared classifier while restricting supervised fitting to the head and calibrator. Additional natural proteins extend the classification evidence, with broader positive-family coverage needed to assess the generalization of the conditioning gain. These findings support combining pretrained and retrieved evolutionary information for Acr candidate prioritization and provide a basis for investigating when homolog context is most informative.

## 8. Data availability

AcrHolo source code and instructions for feature extraction, training, and prediction are freely available under the MIT license at https://github.com/turgaybulut/AcrHolo.

This study reanalyzed published data. Original training, internal, and external benchmarks are in the AcrPLMEvo repository (https://github.com/Ayanami-0330/AcrPLMEvo) (Tan et al., 2026). Additional evaluation data came from PreAcrs (Zhu et al., 2022), Katz (Katz et al., 2024), Census (bioRxiv version 3) (Taranenko et al., 2025) and AcrIF7 (Figueroa et al., 2023) studies and their associated data. Mutation-scan count tables are deposited in GEO under accession GSE254101 (National Center for Biotechnology Information, 2024), and the version-2 raw sequencing data are available at https://doi.org/10.5281/zenodo.13374667 (Stadelmann et al., 2024b). Data selection and processing are described in the Methods.

## 9. Authors’ contributions

TB: Methodology, Software, Writing - original draft, Writing - review & editing. ES: Conceptualization, Methodology, Writing - review & editing. All authors read and approved the final manuscript.

## 10. Supplementary data

Supplementary Methods S1-S3, results S4-S7, Figs. S1-S4, and Tables S1-S7 detail extraction, fitting, populations, statistics, classification, and assay results.

