## Supplementary File for "AcrHolo: Homolog-conditioned Protein Representations for Anti-CRISPR Classification"


#### S1 Representation extraction and model fitting

Table S1 summarizes the frozen representations and fitted components.

Table S1: **Frozen representations and fitted components.**

| Component | Features | Key settings |
| --- | ---: | --- |
| ESM-2 (Lin et al., 2023) | 7680 | 650M UR50D; concatenate layers 16/24/33 |
| MSA Transformer (Rao et al., 2021; Meta AI, n.d.) | 1536 | MSA-1b 100M UR50S; $\leq 64$ rows; layer 12 |
| Frequency profile | 1111 | Query + top $\leq 16$ homologs; four blocks |
| E1 (Jain et al., 2025) | 2560 | 600M; 4096 tokens; final RMS normalization |
| Classifier | – | Balanced logistic regression; L2, $C = 1$ |
| Calibration | – | Unweighted logistic mapping; $C = 1$ |

Embedding branches pool query-residue mean and population standard deviation. Profile blocks comprise lag covariance, query-residue-conditioned mean frequencies, adjacent-position frequency products and an availability indicator. All encoders are frozen; only the classifier and calibrator are fitted. Head features are standardized on fitting data and calibration margins on calibration data. Full extraction, fitting and calibration definitions appear below.

##### S1.1 Encoder windows and numerical precision

ESM-2 represents the query independently, using windows of at most 1,022 residues with stride 511. MSA Transformer uses windows of at most 1,023 query positions with stride 511. A final window ending at the last residue is added when needed. States for each residue are averaged across overlapping windows before pooling over the full query. ESM-2 and MSA states and pooling use 32-bit floating point (FP32), while E1 uses bfloat16 (BF16) parameters with FP32 pooling.

ESM-2 used `facebook/esm2_t33_650M_UR50D` revision `08e4846e537177426273712802403f7ba8261b6c`. MSA Transformer used the `esm_msa1b_t12_100M_UR50S` checkpoint with fair-esm 2.0.0. E1 used `Profluent-Bio/E1-600m` revision `52d959fb87a609d15cf223a485127b29ed5c382a` and official source revision `bfd2620a602248499f3d2583d85a7ecddf0b6e02`.

E1 extraction ran on an NVIDIA GeForce RTX 5050 Laptop GPU using Python 3.12.12, PyTorch 2.8.0+cu128, CUDA 12.8, Transformers 4.56.2, tokenizers 0.22.2, kernels 0.12.3, Triton 3.4.0, and einops 0.8.2. Each forward pass contained one query-context pack, with evaluation mode, gradients disabled, no key-value cache, FP32 rotary buffers, native FlexAttention (`FAST_BLOCK_MASK=1`) and PyTorch RMS normalization. Matrix-multiplication precision was set to `highest`, and pooling used


[*] Correspondence: emre.sefer@ozyegin.edu.tr.

FP32 query states on the CPU with two threads. Checkpoint, source, tokenizer, and configuration hashes were verified before extraction and recorded with the predictor.

Fresh E1 extraction in the reference implementation enforces this GPU/runtime configuration and fixed local source, environment, and checkpoint paths. Prediction consumes pre-extracted feature caches.

#### S1.2 Retrieval, aligned rows and whole-chain context

Retrieval used the CUDA 13 GPU MMseqs2 build `057db43b06817bc1f610cba767f4a8dc8e83622f` (Kallenborn et al., 2025) against UniRef50 (Suzek et al., 2014) release `2026_03`. Reference sequences exactly matching the original training, internal, and external benchmark collections were removed. Searches required E-value $\leq 10^{-3}$, query coverage $\geq 0.5$ and at most 1,000 candidate sequences (`--gpu 1 --threads 2 --cov-mode 2 -a 1`). Other search settings followed this pinned binary's defaults. Hits were ordered by E-value and target identifier, and exact query matches and duplicate complete target sequences were removed.

For MSA Transformer, pairwise hits were projected onto query coordinates. Insertions relative to the query were discarded, while uncovered positions and target deletions became gaps. The query was the first row. If there were at most 64 rows, all were retained. Otherwise, selection started with the query and repeatedly added the unselected row maximizing the *sum* of full-length Hamming distances to all selected rows. Ties followed the initial hit order, which was restored among selected rows for encoding. Gap and ambiguous characters participated in the distance calculation. Without eligible hits, the alignment contained the query alone.

E1 received complete, unaligned homolog chains preceding the query. Block-causal attention allows query states to incorporate preceding homologs (Jain et al., 2025). Queries admitted the 20 canonical amino acids and X. Homolog normalization mapped B to D, Z to E, J to L, and U/O to X, preserving X. Exact-query removal and deduplication followed this normalization. A 4,096-token budget reserved the query's full length plus four boundary tokens. In ranked order, each homolog cost its full length plus four tokens and was accepted if it fit the remaining budget. Oversized chains were skipped. At most 511 homologs were admitted. No chain was cropped. A query exceeding the budget was rejected. Without accepted homologs, E1 processed the query alone (78 of 1,107 training queries). The query-only E1 comparison used the same encoder and pooling with no homolog context.

#### S1.3 Frequency-profile descriptors

The frequency branch used the query and the first 16 eligible distinct hits in ranked order. Let $n_{ia}$ count canonical amino acid $a$ at query position $i$ across these aligned sequences, including a canonical query residue. Gaps, uncovered positions, and noncanonical residues contributed no count. With a uniform pseudocount of total mass one,

$$P_{ia} = \frac{n_{ia} + 1/20}{\sum_{b=1}^{20} n_{ib} + 1}.$$

The descriptors adapt AcrPLMEvo's profile reductions (Tan et al., 2026), using frequencies rather than PSI-BLAST log-odds scores (Altschul et al., 1997). Amino acids followed `ARNDCQEGHILKMFPSTWYV`. Reduced columns $R_{ig} = |G_g|^{-1} \sum_{a \in G_g} P_{ia}$ used the ordered groups `AC, DE, FT, GH, IL, KM, PS, RN, QW, YV, ARND`. Because the final group overlaps earlier groups, these do not form a physicochemical partition.

For query length $L$, let $q_i$ denote the query residue at position $i$, $Q$ denote $R$ or $P$, $\overline{Q}_c$ the mean of column $c$ over all positions, and $N_a$ the number of query positions bearing canonical residue $a$. We calculated centered lag covariance $V$, query-residue-conditioned mean frequencies $B$, and adjacent-position frequency products $D$:

$$
\begin{aligned}
V_{c\ell} &= \frac{1}{L-\ell}\sum_{i=1}^{L-\ell}(Q_{ic}-\overline{Q}_c)(Q_{i+\ell,c}-\overline{Q}_c), \quad \ell = 1,\ldots,10, \\
B_{ab} &= \begin{cases} N_a^{-1}\sum_{i:q_i=a} P_{ib}, & N_a > 0, \\ 0, & N_a = 0, \end{cases} \\
D_{ab} &= \frac{1}{L-1}\sum_{i=1}^{L-1} P_{ia}P_{i+1,b}.
\end{aligned}
$$

Lag values were zero for $L \leq \ell$, and $D$ was zero for $L = 1$. Noncanonical query positions did not enter $B$. Products in $D$ summarize adjacent marginal frequencies, not evolutionary couplings. Reduced then original columns, each in column-lag order, give 310 covariance values, while $B$ and $D$ each give 400 values, flattened in amino acid order. Appending a binary homolog-availability indicator gives 1,111 features. Without an eligible homolog, this entire block was zero before standardization.

#### S1.4 Family partitioning, fitting and calibration

We defined operational families using connected-component clustering in MMseqs2 18.8cc5c (Steinegger and Söding, 2017), requiring at least 30% identity, 80% reciprocal coverage, sensitivity of 7.5, single-step clustering, and candidate/iteration limits equal to population size. Training-family assignments were calculated from the 1,107 training proteins alone. These groups reduce similarity overlap (Teufel et al., 2023) without excluding remote homology. Five-fold stratified group partitioning with shuffle seed 42 kept families together. The fifth fold formed the 221-protein reserve, and the other four supplied 886 development proteins. The development and reserve subsets contained 814 and 204 families, respectively. All families in both subsets were label-homogeneous.

Development used five outer family-held-out folds under the same stratified group rule. Within each outer training partition, a further five-fold stratified group split assigned its first held-out fold to calibration and the other four to fitting (main Fig. 2). All splits used seed 42, and outer fitting seeds were 0-4. Identical partitions compared the three-branch baseline with two otherwise matched extensions, adding either query-only or homolog-conditioned E1 features. Candidates with feasible recall-constrained cutoffs in every fold were ranked by mean balanced accuracy, then specificity and average precision. Selection of the homolog-conditioned model required a gain of at least 0.01 over the baseline and a higher value than query-only E1.

Branch ablations subsequently removed each of the four feature blocks or retained a single block before standardization and fitting. Each configuration used the same family partitions, classifier settings, and calibration rule, with its scaler, classifier, and calibrator fitted separately. Together with the full model and query-only E1 control, these formed ten fixed configurations. Standalone E1 retained homolog conditioning. All configurations were reported without selecting a replacement model.

Features were standardized using fitting-only, 64-bit means and population variances, with unit scale for constant columns. The class-balanced, L2-regularized logistic head used scikit-learn (Pedregosa et al., 2011), $C = 1$, tolerance $10^{-8}$ and at most 2,000 iterations. Calibration used an unweighted Platt-style logistic mapping (Platt, 2000) with $C = 1$, fitted to margins centered and scaled using calibration data alone. We selected the highest threshold $t \in [0.05, 0.95]$ for which the inclusive rule $p \geq t$ retained at least $\lceil 0.95n_+ \rceil$ positives, where $n_+$ is the number of calibration positives. The configuration was invalid if no threshold qualified. The selected head was refitted on all 886 development proteins without augmentation and calibrated on the reserve. Its final cutoff was approximately 0.1178, retaining 39 of 41 positives. The 95% target applies to empirical calibration recall. Population recall and external probability calibration require separate assessment.

###### S1.4.1 Selection history and interpretation

Earlier development compared representations, retrieval settings, supervised heads, encoder adaptation, additional supervision and threshold policies. E1 was evaluated after selection of the three-branch baseline and continuous recall policy. The matched estimates and intervals therefore describe that selected configuration and exclude accumulated model-search uncertainty.

##### S1.5 Comparator provenance and operating policies

Additional panels compare AcrHolo with the earlier frozen 10,327-feature predictor, whose own calibrated threshold was approximately 0.1119. Their deployed differences include separately fitted classifiers and calibrators, with distinct fixed thresholds. The matched development experiment provides the controlled comparison of homolog context.

The published-method entries in main Fig. 4 and Table S4 were obtained from published reports or author-released artifacts. None was generated by our retraining or new model inference. We use these outputs as reported reference evidence, not as independently reproduced evaluations of the original implementations.

For AcrPLMEvo (Tan et al., 2026, n.d.b), we used the authors’ released best-single-seed internal aggregate and recalculated external metrics from their released probabilities and decisions, joined by exact sequence (Tan et al., n.d.a). The internal run was selected by test AUC, with AP, F1, and MCC as successive tie-breakers. It is not an average across seeds. Its internal threshold maximized validation F1, whereas ours followed the calibration-recall rule. The external scores were rounded to four decimals and used the authors’ cutoff of 0.15. Internal per-protein scores were unavailable. Recalculation checks metric arithmetic for the released external predictions; it does not independently validate the source training, selection, or evaluation pipeline.

Internal average precision (AP) and area under the receiver operating characteristic curve (ROC AUC) for AcrPred, AcrNET, PreAcrs, DeepAcr and AcRanker were taken as reported in Fig. 6 of Tan et al. (2026), preserving their three-decimal precision. Their original publications provide method attribution, whereas Tan et al. supply these benchmark values. The authors’ released internal sequence and label file matched our benchmark exactly. Individual comparator cohort membership, predictions, fitting and selection procedures, and AP integration rules could not be independently verified, so these published aggregates support descriptive comparisons only.

Because a complete callable published AcrPLMEvo predictor was unavailable, the additional panels compare the two frozen predictors rather than a substitute author model.

#### S2 Study populations and additional-source eligibility

Table S2 summarizes all study populations and their evidence roles.

To assess overlap in the additional sources, we used a reference set comprising training proteins, previously evaluated proteins, 55 assayed positives in 52 families used in earlier augmentation studies, and the 74-protein Merchant design panel (Merchant et al., 2025). The design panel served only as an exclusion reference. We removed exact matches to this set and grouped source and reference sequences before quality exclusions, preserving related components. Merchant-linked families were excluded entirely, while other reference-family relationships were retained and flagged. The PreAcrs family-new subset had no training, earlier-evaluation, or augmentation members in its components.

##### S2.1 Katz inhibition-assay challenge

The Katz challenge used records explicitly labelled inhibitory or noninhibitory in Supplementary Table 2 of the *Listeria seeligeri* study (Katz et al., 2024), excluding the designated homologs adc37 and adc51 to retain 12 inhibitors and 19 assay nonhits. Nonhits indicate no inhibition of the tested CRISPR systems, rather than universal absence of Acr activity.

Table S2: **Study populations and evidence roles.**

| Population | $n$ (positive) | Families | Role / endpoint |
| --- | --- | --- | --- |
| Training | 1107 (205) | 1018 | Development / calibration |
| **Exploratory benchmarks** | | | |
| Internal | 286 (26) | – | Annotated classification |
| External | 44 (22) | – | Annotated classification |
| Katz (Katz et al., 2024) | 31 (12) | – | CRISPR inhibition assay |
| **Additional natural proteins** | | | |
| PreAcrs (Zhu et al., 2022) | 200 (107) | 115 | Annotated classification |
| PreAcrs, family-new | 97 (7) | 91 | Unlinked subset |
| Census (Taranenko et al., 2025) | 11 (0) | 11 | Assay nonhits |
| **Within-parent variants** | | | |
| AcrIF7 (Figueroa et al., 2023) | 17 | 1 | Mean EOP |
| AcrIIA5 (Stadelmann et al., 2024a) | 2646 | 1 | Mean sort bin |
| **Excluded variants** | | | |
| AcrIIA4 (Stadelmann et al., 2024a) | 1627 | 1 | Merchant-linked; unscored |

Training comprises 886 development and 221 calibration proteins. Positive labels follow source annotations or assay outcomes. In mutant panels, $n$ counts variants with continuous endpoints. Family-new denotes no links to training, earlier evaluation, or augmentation families. Katz tests *L. seeligeri* CRISPR inhibition, and Census contains source-assay nonhits. EOP is efficiency of plating. AcrIF7 and AcrIIA5 each represent one training-related parent, with AcrIF7 also augmentation-related. Family counts are operational.

#### S2.2 Annotated classification

PreAcrs (Zhu et al., 2022) supplied a 352-sequence held-out collection with labels assigned by exact membership in its positive and background pools. Removing 124 training, 26 previously evaluated, and two augmentation matches retained 200 proteins. The 97-protein family-new subset contained seven positives in five families. Of the 107 positives, 97 were literature-labelled, eight carried verification labels, and two lacked mapped metadata. Only six of the eight verification-labelled entries matched their metadata sequences. We therefore retained source labels without asserting experimental validation of every sequence. Backgrounds were phage or mobile-element proteins selected using annotation, length, and similarity filters, rather than assay-confirmed nonhits.

#### S2.3 Natural-candidate screening

The Census panel used Table 2 of bioRxiv version 3 (Taranenko et al., 2025), whose cohort differs from the later PNAS article (Taranenko et al., 2026). Excluding two toxic candidates from 13 complete natural sequences left 11 interpretable assay nonhits in 11 unlinked families. The assay used *E. coli* K-12 BW39671$\Delta$hns, $\lambda$vir, native type I-E Cas expression, $30^\circ$C and 0.2% arabinose. This selected one-class panel supports call fractions, not binary discrimination. A separate homolog screen was excluded because exact control sequences and construct identities could not be resolved.

#### S2.4 AcrIF7 variant reconstruction

AcrIF7 variants were reconstructed from the source mutation map and deposited docking sequences against the 67-residue G2 parent, accession `YP_009152337.1` (Figueroa et al., 2023). The supplied efficiency of plating (EOP) is the JBD18 phage titre on *Pseudomonas aeruginosa* PA14 expressing the mutant relative to wild-type G2, with larger values indicating stronger inhibition in this type I-F assay. Of 23 clones, we excluded one unresolved sequence, one corrupted replicate record, and three sequence–mutation-map conflicts. Two identical truncations were merged, pooling their six replicates. The arithmetic mean of supplied EOP values, preserving zero ties, defined the endpoint for 17 unique variants. Inconsistent phage-titre fields were not used to recalculate it. The diagnostic parent was excluded, and all variants belonged to one training- and augmentation-related family.

##### S2.5 AcrIIA5 count recovery and full-population normalization

The mutation-scan study (Stadelmann et al., 2024a) deposited count tables under GSE254101 (National Center for Biotechnology Information, 2024), an author processing notebook (Jendrusch, n.d.) and a version-2 raw-read release (Stadelmann et al., 2024b). The tables repeat first-bin wild-type counts across sorting bins. We recovered bin-specific counts from the original paired reads using exact overlap, coding-prefix detection, and complete translation, retaining wild type or at most one amino acid mismatch. Recovered missense/stop counts matched all 54,480 deposited cells across both source parents.

For each replicate $r$ and ordinal bin $b \in \{0, 1, 2, 3\}$ of the 140-residue AcrIIA5 construct, we reconstructed the full position-by-21-residue/stop matrix $M_{rb}$. A wild-type-residue slot equals one if translated wild type was observed in that bin, and zero otherwise. Other slots contain variant read counts. Let $v = (j, a)$ denote a position-residue/stop slot and $w_{rb}$ the true wild-type read count. We applied the authors’ complete-population normalization (Fig. S1),

$$
\begin{aligned}
u_{rbv} &= \frac{M_{rbv} + 1}{w_{rb} + 1 + \sum_{j,a}(M_{rbja} + 1)}, \\
f_{rbv} &= \frac{u_{rbv}}{\sum_{c=0}^{3} u_{rcv}}, \qquad y_v = \frac{1}{3} \sum_{r=1}^{3} \sum_{b=0}^{3} b f_{rbv}.
\end{aligned}
\tag{S1}
$$

The denominator includes every position and all 21 slots, including stops, unsupported variants, and wild-type-position slots. Removing these before normalization would change the endpoint.

Eligibility then required a complete standard single amino acid substitution with at least one observed sorted read in *each* biological replicate, summed across its four bins. Stops, unsupported substitutions, and diagnostic wild-type parents were excluded. Initial library counts were descriptive and did not determine membership. The gate retained 2,646 AcrIIA5 substitutions in one training-related family. Both source wild-type parents were exact training matches. The Merchant-linked family exclusion removed all 1,627 supported AcrIIA4 substitutions, and no AcrIIA4 feature or prediction was generated.

The endpoint $y_v$ (mean ordinal bin) measures relief of red fluorescent protein (RFP) repression by catalytically inactive *Streptococcus pyogenes* Cas9 (dSpyCas9) in an *E. coli* CRISPR interference (CRISPRi) assay. Increasing ordinal bin indicates stronger inhibition of DNA binding under these conditions. It is not an absolute fluorescence estimate or a nuclease-cleavage potency measurement.

#### S3 Statistical procedures

Classification measures included average precision, ROC AUC, accuracy, balanced accuracy, recall, specificity, precision, F1, Matthews correlation coefficient (MCC), and confusion counts. Precision-recall and ROC summaries were reported together because class imbalance affects their interpretation (Saito and Rehmsmeier, 2015). Accuracy was the fraction of correct calls. Average precision used step-weighted precision-recall values, while balanced accuracy averaged recall and specificity. Development summaries averaged outer-fold metrics equally, without pooling scores from separately fitted models.

95% percentile intervals used 10,000 shared paired bootstrap draws with seed 42. Development analyses sampled intact families uniformly with replacement within each outer fold and label stratum, retaining all members and sharing draws across models before averaging fold metrics equally. Original benchmark analyses resampled cases within class. Additional natural panels sampled operational families uniformly with replacement, retaining all members of each sampled

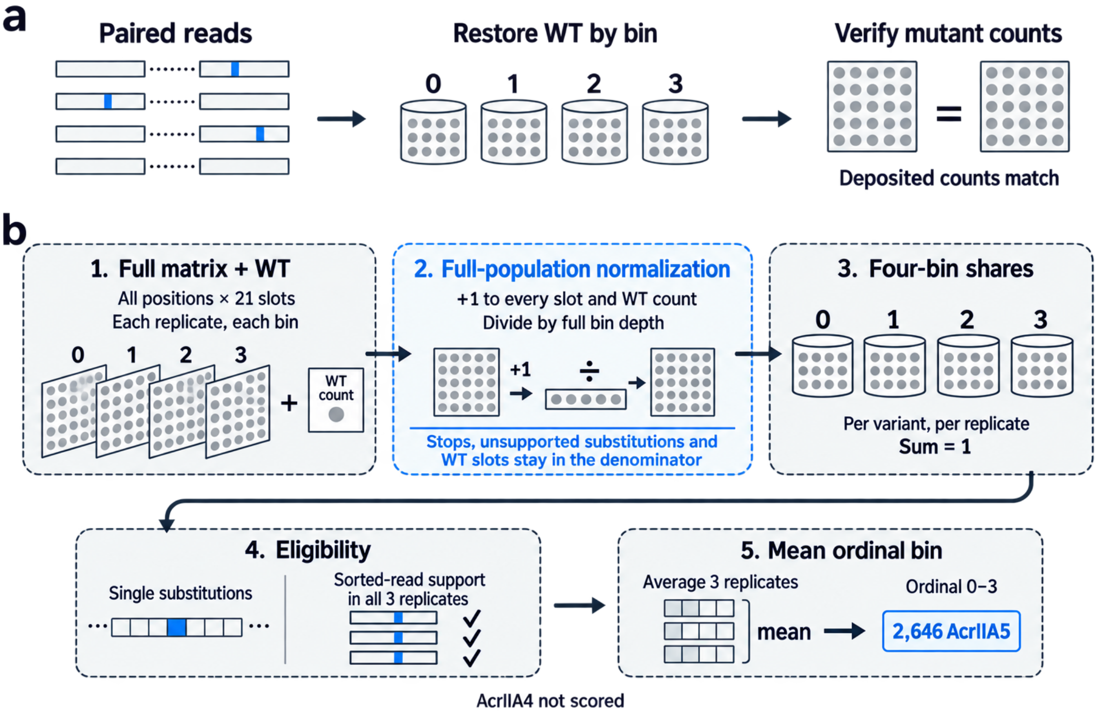


Figure S1: **Complete-population normalization preserves the source mean-bin endpoint.** (a) Paired reads restore bin-specific wild-type (WT) counts and reproduce deposited mutant counts. (b) The full count matrix and WT counts receive unit pseudocounts before population normalization and four-bin shares. Eligibility follows normalization, and mean ordinal bins average three replicates. Stops, unsupported substitutions, and WT-position slots remain in the denominator. Only AcrIIA5 supplies scored variants, with AcrIIA4 excluded. Read, matrix, and bin drawings are schematic.

**Alt text:** Two schematic panels show recovery of bin-specific wild-type counts from paired reads and normalization of the complete variant-count matrix. Unit pseudocounts precede population normalization and bin-share calculation. Eligibility filtering follows normalization, and three replicates yield the mean ordinal-bin endpoint.

family and preserving mixed-label components. One-class panels supported call-fraction reporting, rather than AP or ROC AUC. Additional intervals covered balanced accuracy, recall, specificity, call fractions, and paired differences. Their average precision and ROC AUC were point estimates. Undefined draws were omitted separately by statistic and counted. PreAcrs family-new balanced accuracy and its paired difference had 9,948 valid draws, with 52 omitted for lacking positives. With no observed positive misses, this empirical bootstrap cannot represent unobserved false negatives. Paired classification comparisons also used exact McNemar testing, and external accuracy used exact binomial intervals. These case-level procedures assume independent proteins. Intervals are conditional on fixed models, calibration and source definitions and exclude model-search and refitting uncertainty. No multiplicity adjustment was applied.

Functional panels used within-parent Spearman correlation, with average ranks for ties and undefined correlations for constant vectors. Each contains one parent family, so associations are descriptive, without independent-mutant significance tests or confidence intervals. We analysed each assay separately and treated classifier probabilities as class scores rather than potency estimates.

### S4 Detailed classification results

#### S4.1 Homolog conditioning improves matched development classification

Main Fig. 3 reports the matched development contrasts. AcrHolo's balanced-accuracy gains were 1.64 percentage points over three-branch (conditional 95% interval, 0.49-2.94; four of five folds) and 2.41 over query-only E1 (0.53-4.29; all five folds), satisfying the selection criterion. AP and ROC AUC increased by 0.0253 and 0.0090 over three-branch, with paired intervals excluding zero. Their contrasts against query-only E1 included zero, so the conditioning-versus-query-only result is clearest in balanced accuracy. These intervals remain conditional on the selected procedure and fixed fits (Methods S3).

#### S4.2 Branch ablations identify complementary classification information

Table S3 gives feature dimensions and fold-mean metrics for branch-removal and standalone refits. All branch-removal balanced-accuracy intervals excluded zero, whereas AP intervals for removing ESM-2, MSA Transformer, or frequency profiles included zero (main Fig. 3f,g). ESM-2 removal traded specificity for recall. The full AcrHolo classifier exceeded every standalone branch in balanced accuracy, including a gain of 5.03 percentage points over conditioned E1 (1.46-7.55). These refits assess predictive contributions under the selected features and regularization, rather than biological mechanisms.

#### S4.3 Classification across the original benchmarks

On the internal benchmark, AcrHolo achieved average precision of 0.7846 and ROC AUC of 0.9664, the highest ranking point estimates among the eight displayed predictors (Table S4; Fig. S3). Internal F1/MCC were 0.5581/0.5540 for AcrHolo and 0.6774/0.6500 for the released AcrPLMEvo reference (Tan et al., 2026). Operating policies differ, and the aggregate comparisons are descriptive (Methods S1).

Relative to our earlier three-branch predictor, AcrHolo made 11 fewer false-positive calls and one fewer true-positive call. The paired accuracy comparison gave 13 gains and three losses (nominal exact $p = 0.0213$), while the average-precision and balanced-accuracy difference intervals both included zero. The improvement was therefore clearest in the observed fixed-cutoff decisions rather than the paired ranking estimates.

On the external benchmark, AcrHolo correctly classified 42 of 44 proteins (95.45% accuracy) and detected all 22 source positives. Its F1 and MCC were 0.9565 and 0.9129, compared with 0.9268 and 0.8718 for the released AcrPLMEvo calls (41 of 44 correct; 93.18% accuracy). The paired difference comprised three recovered author false negatives and two introduced false positives (exact

Table S3: **Matched branch ablations on family-held-out development data.**

| Configuration | Features | BA | AP | Recall | Specificity |
| --- | ---: | ---: | ---: | ---: | ---: |
| **AcrHolo** | 12,887 | **0.8189** | **0.8619** | 0.9273 | **0.7106** |
| **Branch removal** | | | | | |
| Without ESM-2 | 5,207 | 0.7732 | 0.8464 | **0.9634** | 0.5829 |
| Without MSA | 11,351 | 0.8064 | 0.8614 | 0.9091 | 0.7037 |
| Without frequency | 11,776 | 0.8090 | 0.8550 | 0.9212 | 0.6967 |
| Without E1 | 10,327 | 0.8025 | 0.8367 | 0.9152 | 0.6898 |
| **Standalone branches** | | | | | |
| ESM-2 only | 7,680 | 0.7648 | 0.8282 | 0.8909 | 0.6387 |
| MSA only | 1,536 | 0.7429 | 0.7161 | 0.9513 | 0.5346 |
| Frequency only | 1,111 | 0.5767 | 0.6593 | 0.9455 | 0.2080 |
| E1 only | 2,560 | 0.7686 | 0.8132 | 0.9392 | 0.5980 |

Values are equal-weight means over the same five held folds. BA denotes balanced accuracy and AP average precision. Bold marks the best value in each metric column. The recall-constrained cutoff was feasible in all folds for every configuration. The separately fitted query-only E1 control is shown in main Fig. 3. E1-only uses homolog context.

McNemar $p = 1.0$). External AP/ROC AUC were 0.9938/0.9938 for AcrHolo and 1.0000/1.0000 for the released reference (Fig. S4). AcrHolo and three-branch made identical external decisions; their separate calibrators and thresholds followed the same continuous recall rule.

On the Katz inhibition-assay challenge, AcrHolo had an ROC AUC of 0.5175, close to chance, with unchanged decisions relative to the earlier predictor (Katz et al., 2024). This assay endpoint provided a distinct test from annotated classification.

#### S4.4 Additional annotated classification

Table S5 provides PreAcrs (Zhu et al., 2022) ranking metrics, confusion counts, and paired intervals at the frozen cutoffs. Figure S2 places these results alongside the supporting assays. Both predictors detected all observed source positives, and AcrHolo made one fewer background positive call in both the full population and its nested family-new subset. Both paired balanced-accuracy intervals included zero. The subset's precision was 0.50, with only seven positives across five families and annotation-derived backgrounds. Both predictors scored all 2,874 eligible additional sequences without extraction failures.

### S5 Supporting assay and functional evaluations

#### S5.1 Census assay nonhits

Among 11 interpretable source-assay nonhits in the selected Census candidate screen (Taranenko et al., 2025), AcrHolo made four positive calls versus five for the earlier predictor (Table S6). Their paired difference interval included zero. This selected *E. coli* type I-E panel measures call frequency among assay nonhits.

#### S5.2 Within-parent mutant function

Table S7 reports within-parent Spearman correlations for AcrIF7 plating efficiency (Figueroa et al., 2023) and AcrIIA5 mean sort bin (Stadelmann et al., 2024a). Each panel represents one training-related parent. Figure S2 shows little monotonic association between class scores and either endpoint.

Table S4: **Original benchmark comparisons.**

| Predictor | AP ↑ | AUC ↑ | F1 ↑ | MCC ↑ | Counts |
| --- | --- | --- | --- | --- | --- |
| **Internal** ($n = 286$) | | | | | |
| **AcrHolo (ours)** | **0.7846** | **0.9664** | 0.5581 | 0.5540 | 24/224/36/2 |
| AcrPLMEvo[†] (Tan et al., 2026, n.d.b) | 0.7776 | 0.9648 | **0.6774** | **0.6500** | – |
| Three-branch | 0.7770 | 0.9598 | 0.5102 | 0.5172 | 25/213/47/1 |
| AcrPred[†] (Dao et al., 2023) | 0.737 | 0.950 | – | – | – |
| AcrNET[†] (Li et al., 2023) | 0.688 | 0.924 | – | – | – |
| PreAcrs[†] (Zhu et al., 2022) | 0.654 | 0.896 | – | – | – |
| DeepAcr[†] (Wandera et al., 2022) | 0.448 | 0.816 | – | – | – |
| AcRanker[†] (Eitzinger et al., 2020) | 0.392 | 0.849 | – | – | – |
| **External** ($n = 44$) | | | | | |
| **AcrHolo (ours)** | 0.9938 | 0.9938 | **0.9565** | **0.9129** | 22/20/2/0 |
| Three-branch | 0.9980 | 0.9979 | **0.9565** | **0.9129** | 22/20/2/0 |
| AcrPLMEvo | **1.0000** | **1.0000** | 0.9268 | 0.8718 | 19/22/0/3 |
| **Katz assay challenge** ($n = 31$) | | | | | |
| **AcrHolo (ours)** | **0.4552** | **0.5175** | **0.5625** | **0.1741** | 9/8/11/3 |
| Three-branch | 0.4505 | **0.5175** | **0.5625** | **0.1741** | 9/8/11/3 |

AP, average precision; AUC, ROC AUC; counts, TP/TN/FP/FN. Three-branch is the earlier frozen model without E1. Bold marks the highest displayed estimates, including ties, rather than statistical significance. Arrows show preferred directions.

† marks internal reference aggregates from AcrPLMEvo’s released best-single-seed run with a validation-F1 threshold and five predictors reported to three decimals in its Fig. 6. Dashes indicate unavailable values. External author metrics were recalculated from released four-decimal probabilities and decisions at the authors’ cutoff (Tan et al., n.d.a). All cohorts are exploratory.

Table S5: **PreAcrs classification at the frozen cutoffs.**

| Predictor | BA ↑ [95% interval] | AP ↑ | AUC ↑ | Counts |
| --- | --- | --- | --- | --- |
| **All eligible proteins** ($n = 200$) | | | | |
| **AcrHolo (ours)** | **0.9624** [0.9333, 0.9877] | **0.9995** | **0.9994** | 107/86/7/0 |
| Three-branch | 0.9570 [0.9259, 0.9835] | 0.9984 | 0.9981 | 107/85/8/0 |
| Paired BA difference: +0.54 pp [0.00, 1.72] | | | | |
| **Family-new subset** ($n = 97$; 7 positives in 5 families) | | | | |
| **AcrHolo (ours)** | **0.9611** [0.9310, 0.9880] | **1.0000** | **1.0000** | 7/83/7/0 |
| Three-branch | 0.9556 [0.9231, 0.9831] | 0.9214 | 0.9921 | 7/82/8/0 |
| Paired BA difference: +0.56 pp [0.00, 1.74] | | | | |

BA, balanced accuracy; AP, average precision; AUC, ROC AUC; counts, TP/TN/FP/FN; pp, percentage points. Bold marks the best displayed estimates, not statistical significance. Arrows show preferred directions. AP and AUC are point estimates. Brackets show conditional 95% whole-family bootstrap intervals. Paired differences are AcrHolo minus three-branch.

Backgrounds are annotation-derived, not experimental nonhits. Neither predictor missed an observed positive, so these intervals cannot quantify false-negative risk in unobserved positive families.

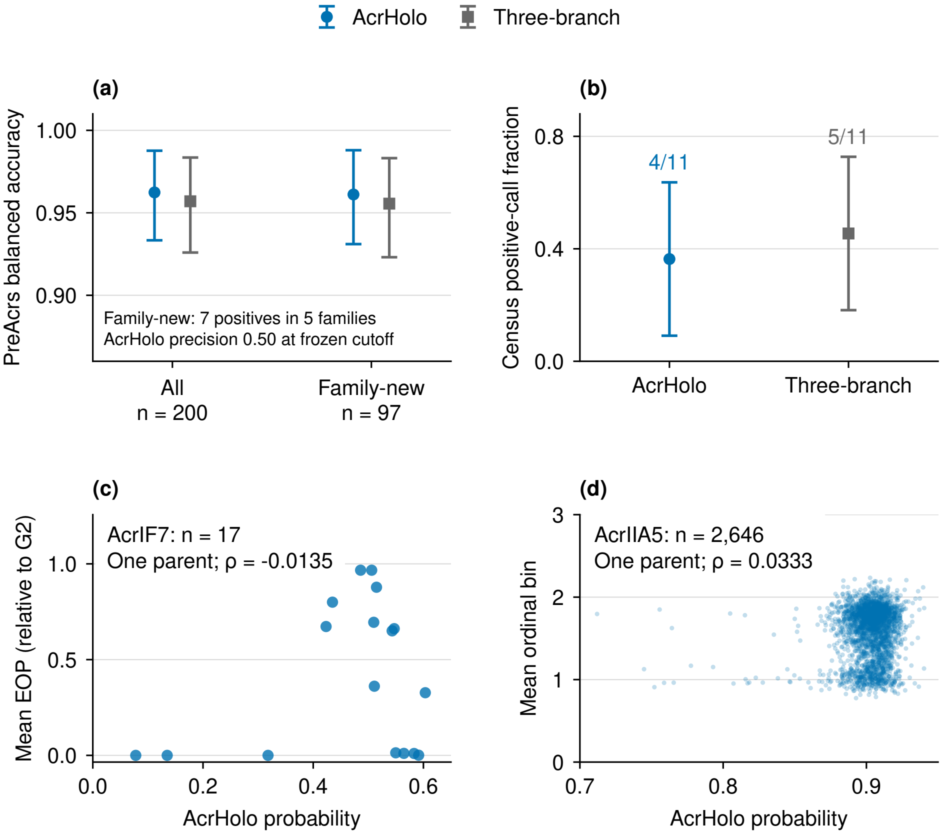



Figure S2: **Classification and functional assays assess distinct prediction endpoints.** (a) PreAcrs balanced accuracy and (b) positive-call fractions among 11 Census nonhits, with conditional 95% whole-family intervals. Paired intervals include zero (Tables S5 and S6). (c,d) AcrHolo probabilities versus AcrIF7 mean plating efficiency and AcrIIA5 mean ordinal bin. Each functional panel represents one training-related parent, so correlations are descriptive, without potency calibration.

**Alt text:** Both predictors show similar PreAcrs balanced accuracy and Census positive-call fractions. Plots of AcrHolo probabilities against AcrIF7 plating efficiency and AcrIIA5 mean sort bin show little monotonic association between class scores and these assay endpoints.

Table S6: **Positive calls among Census assay nonhits.**

| Predictor | Positive calls | Fraction ↓ [95% interval] |
|---|---:|---:|
| **AcrHolo (ours)** | 4/11 | **0.3636** [0.0909, 0.6364] |
| Three-branch | 5/11 | 0.4545 [0.1818, 0.7273] |
| Paired fraction difference: −9.09 pp [−27.27, 0.00] | | |

Brackets show conditional 95% whole-family bootstrap intervals at frozen cutoffs. The paired difference is AcrHolo minus three-branch, in percentage points (pp). Bold marks the lower fraction, not statistical significance. This non-hit-only panel cannot establish general specificity or sensitivity.

Table S7: **Within-parent associations with mutant function.**

| Parent | $n$ | Endpoint | **AcrHolo (ours)** $\rho$ | Three-branch $\rho$ |
|---|---:|---|---:|---:|
| AcrIF7 | 17 | Mean EOP | −0.0135 | 0.0738 |
| AcrIIA5 | 2646 | Mean sort bin | 0.0333 | 0.0015 |

$\rho$, Spearman correlation of class probability with function; $n$, eligible variants; EOP, efficiency of plating; sort bin, ordinal fluorescence-sort bin. Each panel represents one training-related parent, so correlations are descriptive point estimates, without potency calibration.

### S6 Original benchmark precision-recall curves

Figure S3 complements the original benchmark comparisons in Table S4 by showing ranking and the frozen operating points.

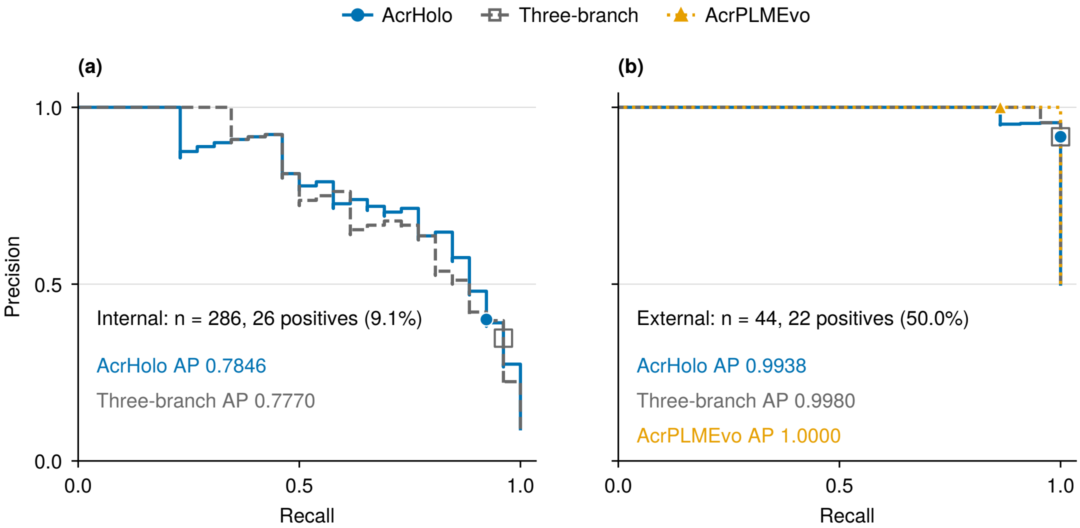



Figure S3: **Precision-recall curves distinguish ranking from frozen-cutoff performance.** (a) Internal cohort ($n = 286$, 26 positives). (b) External cohort ($n = 44$, 22 positives). AP denotes average precision, and symbols mark frozen operating points. AcrHolo and three-branch curves use raw decision scores, with calls at their respective calibration-recall thresholds. AcrPLMEvo is shown only externally, using released four-decimal probabilities and the authors’ cutoff of 0.15 (Tan et al., n.d.a). Individual internal scores were unavailable. The AcrHolo and three-branch external operating points coincide. Both cohorts were previously inspected, so these descriptive comparisons are exploratory.

**Alt text:** Internal and external precision-recall curves for AcrHolo and three-branch, with released AcrPLMEvo predictions included externally. AcrHolo’s internal average precision is 0.7846. At the external cutoffs, AcrHolo and three-branch recover all 22 positives; AcrPLMEvo recovers 19.

### S7 External benchmark ranking

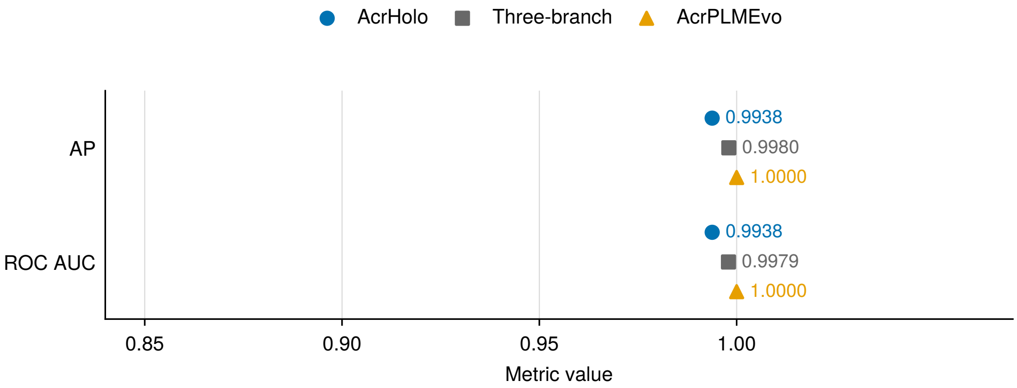


Figure S4: **External ranking metrics for AcrHolo and reference predictors.** AP and ROC AUC for 44 proteins (22 positives), using raw decision scores for AcrHolo and three-branch and author-released four-decimal probabilities for AcrPLMEvo (Tan et al., n.d.a). Points are descriptive estimates without uncertainty bars. Main Fig. 4c shows accuracy, F1, and MCC at the respective frozen cutoffs. This previously inspected cohort is exploratory.

**Alt text:** External AP/ROC AUC: AcrHolo, 0.9938/0.9938; three-branch, 0.9980/0.9979; AcrPLMEvo, 1.0000/1.0000.
